# Integration of thermodynamic descriptors into quantitative structure-property relationship models for aqueous solubility prediction in drug discovery

**DOI:** 10.64898/2026.12.12.773172

**Authors:** Seungbeom Choi, Chanjin Kim, Minsang Koo, Hyeonjin Choi, Taeseok Choi, Yunseong Shin, Jieun Joo, Hayoung Choi, Sangyul Baik, Jeyun Jo

## Abstract

Aqueous solubility is a critical physicochemical property in drug candidate selection and formulation development. This study evaluated quantitative structure-property relationship (QSPR) models and thermodynamic calculations for aqueous solubility prediction and investigated whether thermodynamic descriptors could improve structure-based predictions. Random forest and XGBoost models were developed using random and scaffold splits and evaluated on independent external datasets. Prediction errors were examined in relation to structural similarity, descriptor contributions, and the thermodynamic factors governing solubility. Direct thermodynamic calculations were performed using solid-liquid equilibrium with structure-based estimates of melting temperature and enthalpy of fusion and infinite-dilution activity coefficients calculated by COSMO-SAC. These thermodynamic properties were incorporated into QSPR models, with structure-based activity coefficient estimates used where direct values were unavailable. Conventional QSPR models generally yielded lower prediction errors than direct thermodynamic calculations. Incorporating thermodynamic descriptors into QSPR models modestly reduced overall prediction errors, with larger improvements in selected physicochemical subgroups. Conventional XGBoost tended to overestimate solubility when the fusion penalty was high and the solution-phase penalty was low, and to underestimate solubility in the opposite regime. Thermodynamic descriptor integration reduced both prediction biases, demonstrating its potential to improve aqueous solubility prediction in physicochemical domains where conventional structure-based models exhibit systematic errors.

## Introduction

Early characterization of the physicochemical properties of large numbers of compounds is important in drug discovery, where time and resources are limited. Aqueous solubility affects drug dissolution, absorption, and formulation development and is a key consideration in assessing the developability of drug candidates (Bergström and Larsson 2018). However, experimental solubility measurements depend on temperature, pH, solid-state form, and equilibration conditions, and screening large compound libraries is time-consuming and costly. *In silico* approaches have therefore been developed to estimate aqueous solubility from molecular structure. Among these approaches, quantitative structure–property relationship (QSPR) modeling establishes quantitative relationships between molecular descriptors and the property of interest (Delaney 2004). The development of AqSolDB, which integrates experimental solubility data from multiple sources, has further facilitated the development and evaluation of data-driven models for diverse compounds (Sorkun et al. 2019).

Nonlinear machine learning algorithms, including random forest (RF) and gradient boosting, have been widely applied to molecular property prediction. These algorithms can model complex relationships among molecular descriptors that are not adequately captured by conventional linear models (Yang et al. 2019). Predictive performance, however, depends not only on model architecture but also on the chemical diversity of the training data and the composition of the evaluation set. Random splitting strategy may place structurally similar compounds in both the training and test sets and may thus overestimate performance for compounds with novel scaffolds. Scaffold-based splitting provides an alternative means of assessing generalizability to compounds structurally distinct from those in the training set (Bemis and Murcko 1996, Yang et al. 2019). Assessment of the practical applicability of solubility prediction models therefore requires independent external validation and analysis of structural similarity to the training compounds in addition to internal testing.

Although machine learning-based QSPR models can achieve high predictive accuracy, the physical contributions underlying individual predictions are difficult to distinguish. In particular, high descriptor importance does not necessarily explain the thermodynamic mechanism by which that descriptor affects solubility. Aqueous solubility depends on both solid-state stability and solute–solvent interactions in solution; thus, the fusion properties of the solid and the nonideality of the liquid phase should be considered (Bergström and Larsson 2018). Approaches such as the general solubility equation (GSE), which incorporates melting point and partition coefficient, have been developed to account for these contributions separately (Ran and Yalkowsky 2001). For novel compounds lacking experimental physicochemical data, computational methods are needed to estimate the relevant thermodynamic properties from molecular structure.

Thermodynamic calculations based on solid–liquid equilibrium provide a physical basis for estimating aqueous solubility from melting temperature (*T*_m_), enthalpy of fusion (Δ*H*_fus_), and the liquid-phase activity coefficient. The conductor-like screening model for segment activity coefficient (COSMO-SAC) describes the nonideality of liquid mixtures using molecular surface screening charge density distributions and enables the calculation of activity coefficients reflecting solute–solvent interactions (Lin and Sandler 2002, Hsieh et al. 2010). Combining structure-based estimates of fusion properties with COSMO-SAC activity coefficients enables thermodynamic solubility calculations for compounds with limited experimental thermal property data.

In this study, RF and XGBoost QSPR models were developed using AqSolDB and evaluated through random and scaffold splitting, independent external validation, structural similarity analysis, and descriptor analysis. The same fusion-property estimators were used for direct solid-liquid equilibrium calculations and thermodynamic descriptor integration. Estimated melting temperatures, enthalpies of fusion, and infinite-dilution activity coefficients were incorporated into the QSPR models. Activity coefficients were obtained from COSMO-SAC calculations where available and otherwise estimated from molecular structures. Prediction errors were examined across thermodynamic regimes and physicochemical subgroups to identify conditions under which thermodynamic information complements structural descriptors. Based on these findings, we propose a thermodynamics-integrated QSPR (Thermo QSPR) framework that complements conventional structure-based QSPR by reducing prediction errors in specific physicochemical domains.

## Results

### Molecular property distributions under different dataset splitting strategies

QSPR models for the prediction of aqueous solubility (logS) were developed using molecular descriptors calculated for 9,878 compounds in AqSolDB (Fig. 1A). Random and scaffold-based splitting were used for model evaluation, with 7,902 (80%) and 1,976 (20%) compounds assigned to the training and test sets, respectively, for each splitting strategy (Fig. 1B).

**Fig. 1.**
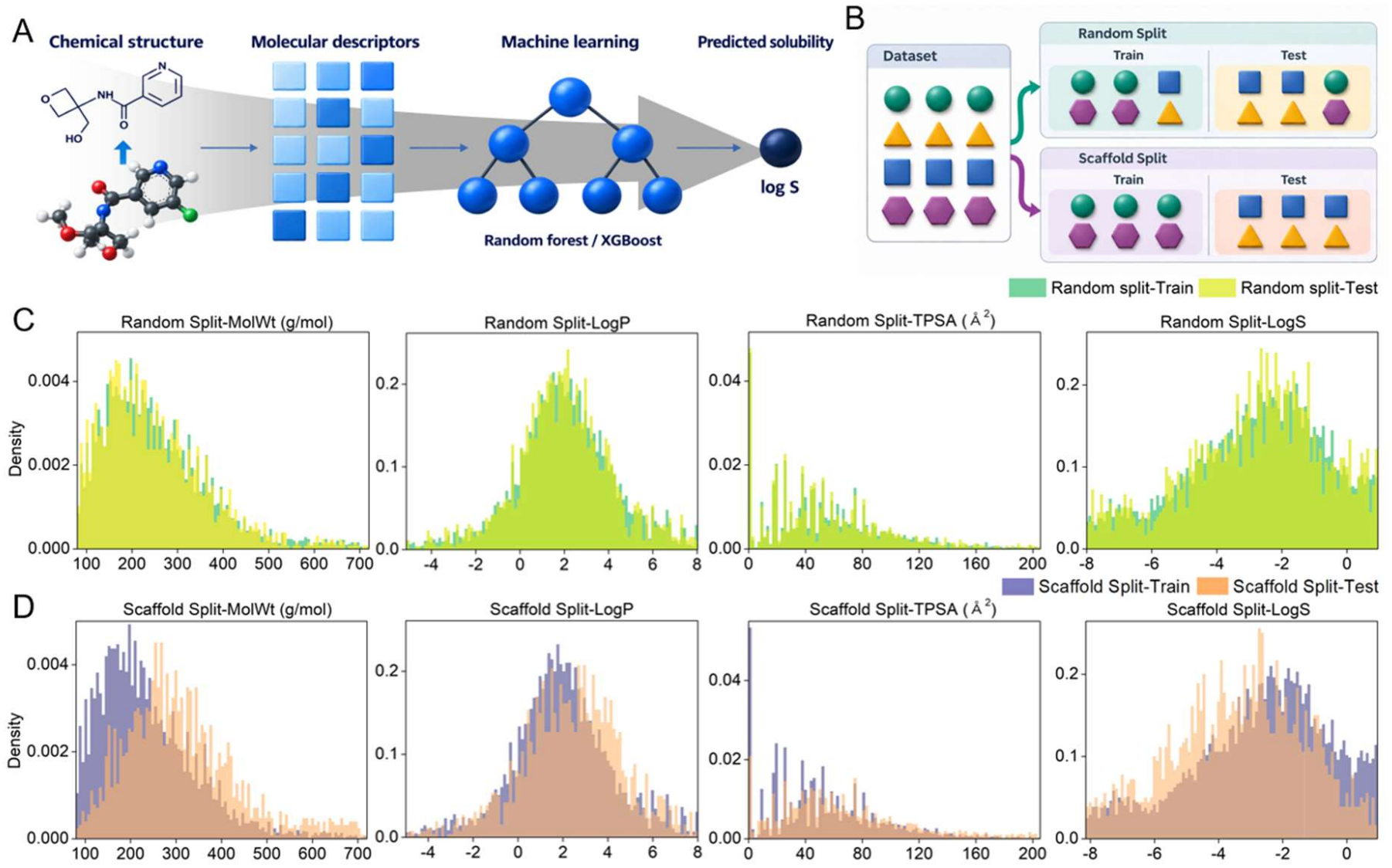
Schematic illustration of the QSPR-based aqueous solubility prediction workflow and comparison of dataset splitting strategies. (**A**) Schematic of the molecular structure-based aqueous solubility prediction workflow. (**B**) Random and scaffold-based dataset splitting strategies. Distributions of molecular weight (MW), lipophilicity (logP), topological polar surface area (TPSA), and experimental logS in the training and test sets under (**C**) random and (**D**) scaffold splitting. Training and test sets are shown in green and yellow for random splitting, and purple and orange for scaffold splitting, respectively.

The distributions of MW, lipophilicity (logP), TPSA, and experimental logS were compared between the training and test sets. Under random splitting, the distributions of all four properties largely overlapped (Fig. 1C). In contrast, scaffold splitting produced more pronounced differences, particularly in MW and logS. The scaffold test set shifted toward higher MW and lower logS relative to the training set, whereas the distributions of logP and TPSA overlapped substantially (Fig. 1D). The SMDs of all evaluated molecular properties were 0.035 or less under random splitting (Table 1). Under scaffold splitting, larger differences were observed for MW (SMD = 0.777), HBA count (0.656), and TPSA (0.496). Mean logS decreased from −2.72 in the training set to −3.48 in the test set. Thus, the two splitting strategies yielded distinct physicochemical distributions and provided different evaluation conditions for comparing model generalizability.

**Table 1.**
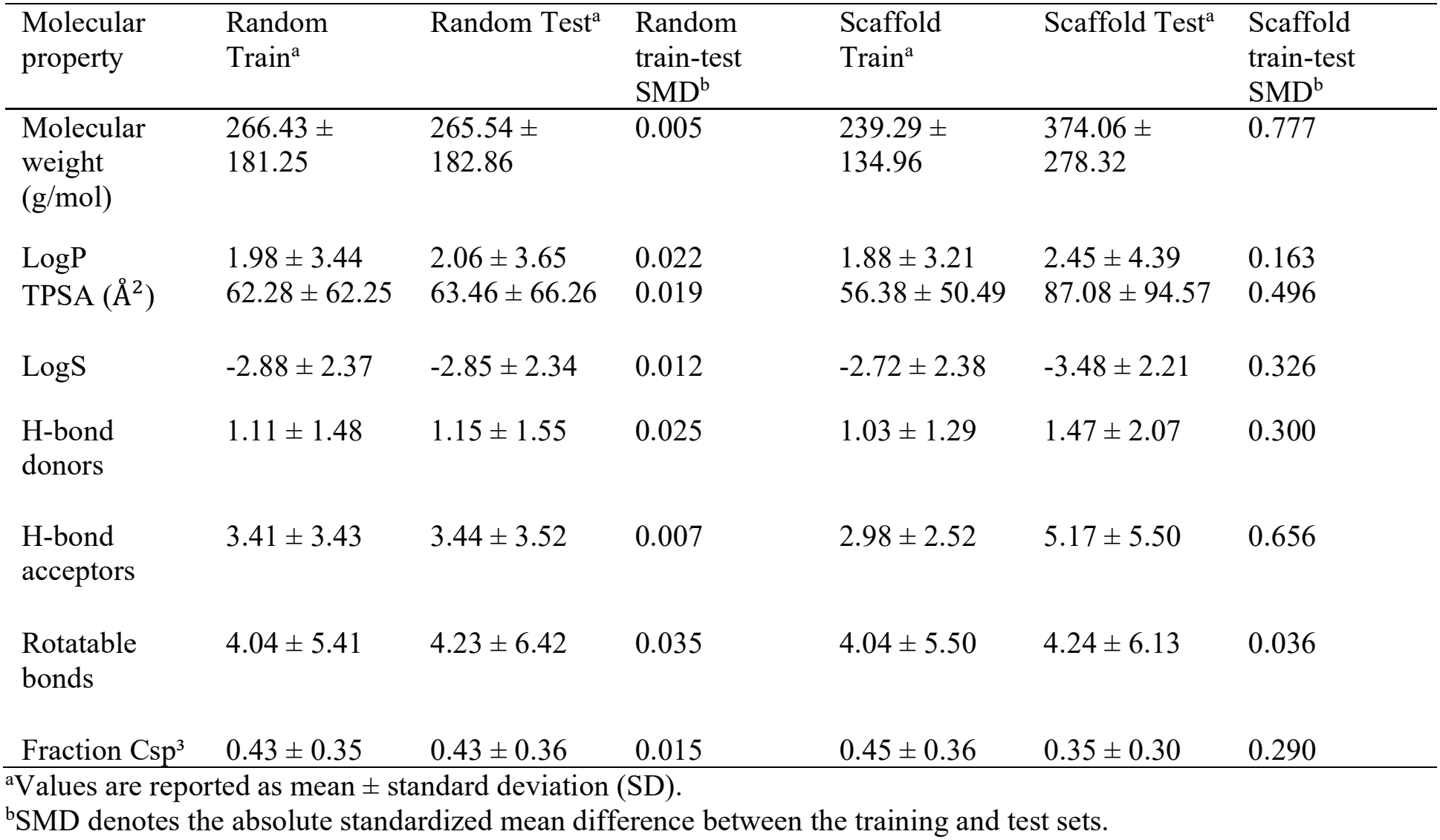
Comparison of molecular properties between training and test sets under random and scaffold splitting.

### Predictive performance and generalizability under different splitting strategies

Linear regression using logP alone, ridge regression, RF, and XGBoost were evaluated to compare solubility prediction performance across descriptor sets and splitting strategies. Under random splitting, the R^2^ values of RF and XGBoost were 0.7694 and 0.7879, respectively, exceeding those of logP-only linear regression (0.3871) and ridge regression (0.5098; Fig. 2A). Under scaffold splitting, the R^2^ values of RF and XGBoost decreased to 0.6489 and 0.6594, respectively, whereas those of logP-only linear regression and ridge regression decreased to 0.3477 and 0.3427, respectively (Fig. 2B). The nonlinear models achieved higher predictive accuracy than the linear models under both splitting strategies, although performance generally decreased under scaffold splitting. Across the combined external dataset, the MAEs ranged from 1.0660 to 1.0746 log units for the four nonlinear models (Supplementary Table S1).

**Fig. 2.**
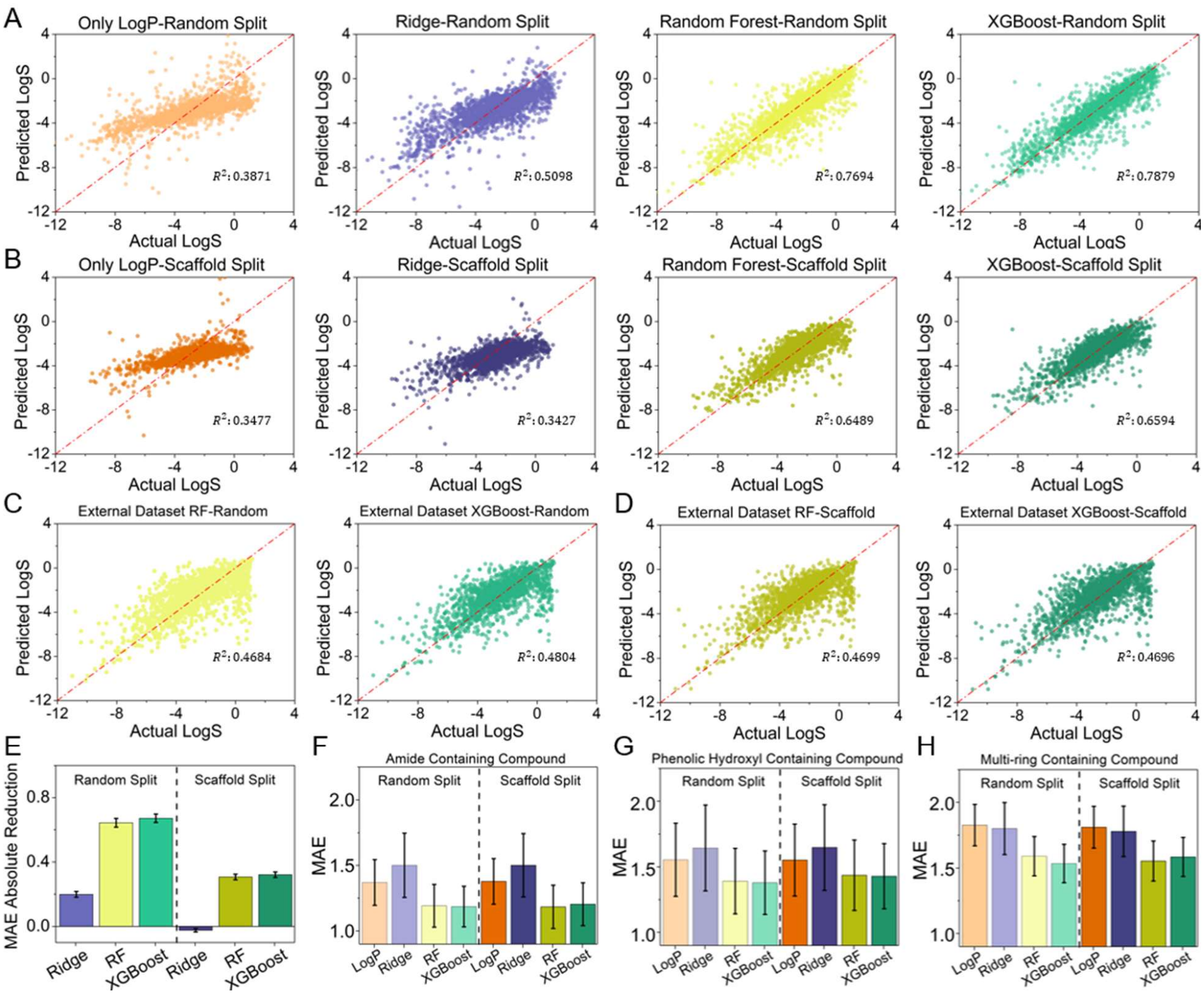
Predictive performance and generalizability of QSPR models across data-splitting strategies and molecular subgroups. Experimental versus predicted aqueous solubility (logS) for LogP-only linear regression, Ridge regression, random forest (RF), and XGBoost under (**A**) random and (**B**) scaffold splits (n = 1,976 per split). External validation of RF and XGBoost models trained using (**C**) random and (**D**) scaffold splitting (n = 1,649). (**E**) reduction in mean absolute error (MAE) compared with the logP-only baseline under each splitting strategy. MAE across (**F**) amide-containing (n = 219), (**G**) phenolic hydroxyl-containing (n = 112), and (**H**) three-or-more-ring compounds (n = 313). Dashed lines indicate perfect agreement; error bars represent 95% bootstrap confidence intervals (CIs).

Generalizability beyond the internal test sets was assessed using an external dataset of 1,649 compounds from which structural duplicates with AqSolDB had been removed. The external R^2^ values of RF and XGBoost trained using random splitting were 0.4684 and 0.4804, respectively (Fig. 2C), compared with 0.4699 and 0.4696 for models trained using scaffold splitting (Fig. 2D). External performance was comparable between the two splitting strategies, and R^2^ values were lower than those obtained during internal testing. RF and XGBoost also showed greater reductions in MAE from the logP-only linear regression baseline under random splitting than under scaffold splitting (Fig. 2E).

To examine prediction errors in structural subgroups of the external dataset, MAE was compared among compounds containing amide groups (n = 219), phenolic hydroxyl groups (n = 112), or three or more rings (n = 313; Fig. 2F–H). RF and XGBoost exhibited lower prediction errors than the linear models in all three subgroups. However, compounds containing three or more rings showed relatively high MAE, with substantial errors remaining even for the nonlinear models. The improvement in predictive performance obtained with the nonlinear models was observed across structurally distinct subgroups, although prediction errors remained substantial in some compound classes.

### Predictive performance in relation to structural similarity

To examine the structural basis of prediction errors during external validation, the maximum Tanimoto similarity between each external compound and the training compounds was calculated. Among the 1,559 compounds in OChemUnseen, 173 exhibited absolute prediction errors exceeding 2 logS units in all four RF and XGBoost models and were assigned to the common high-error group. These compounds exhibited lower similarity to the training compounds than the remaining compounds, and the two similarity distributions differed significantly (Fig. 3A). The high-error group was more frequently represented in regions of low structural similarity. Prediction errors generally decreased with increasing structural similarity (Fig. 3B). Comparisons across similarity intervals revealed a similar trend, with relatively high MAE for compounds with Tanimoto similarities below 0.30 (Fig. 3C). In the risk-coverage analysis, in which compounds were included in descending order of structural similarity, MAE generally increased with coverage across all four models (Fig. 3D). Pearson correlation analysis of the 22 molecular descriptors revealed similar correlation patterns under random and scaffold-based splitting, with strong positive correlations among descriptors associated with molecular size and structural complexity (Fig. 3E). In the leave-one-descriptor-out analysis, the removal of logP resulted in the largest increase in external MAE across all four nonlinear models, whereas the removal of most other descriptors resulted in relatively small changes in predictive performance (Fig. 3F).

**Fig. 3.**
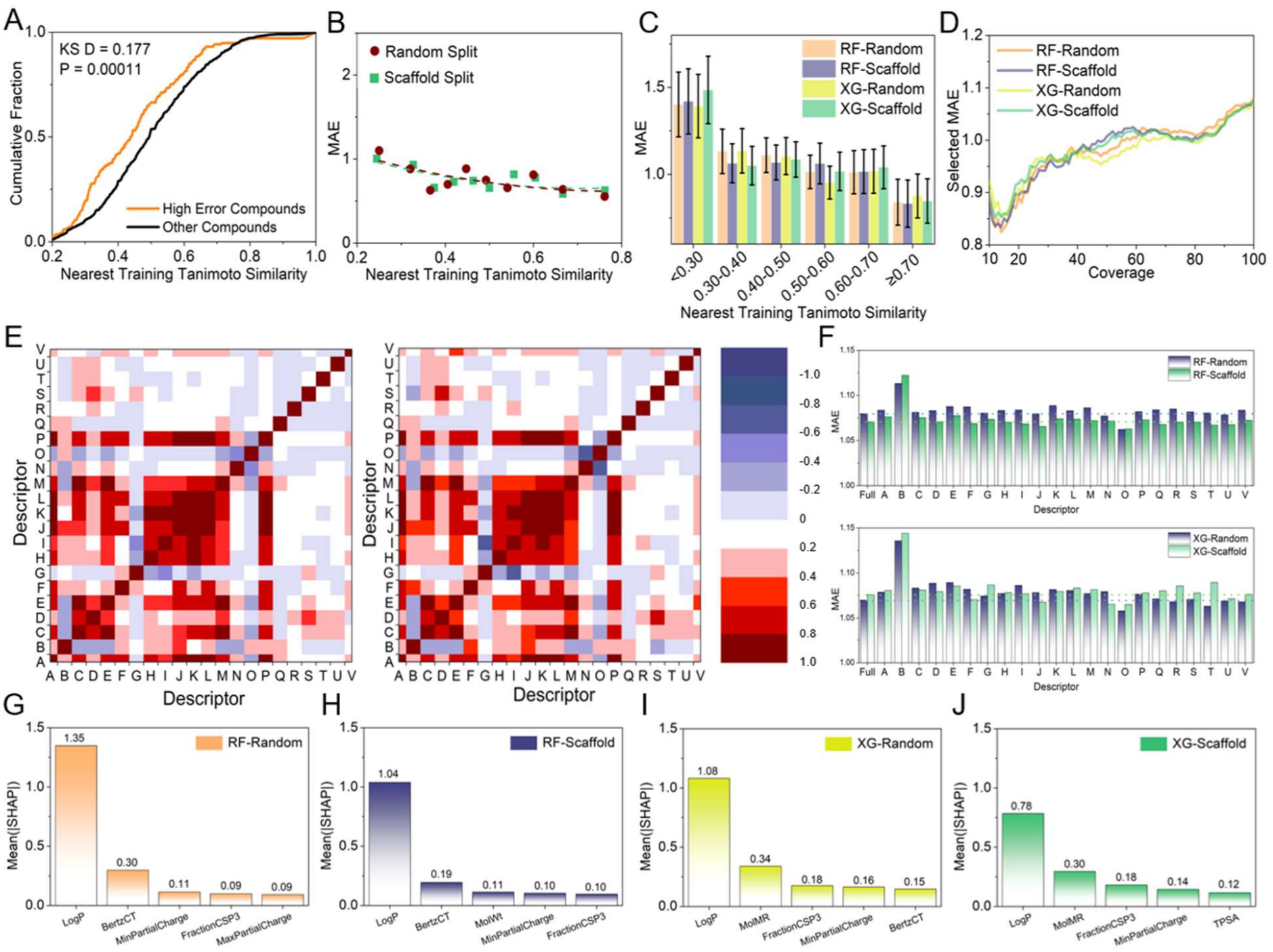
Structural similarity, descriptor analysis, and model interpretability in aqueous solubility prediction. (**A**) Cumulative distribution of nearest-training-set Tanimoto similarity for high-error and remaining external compounds. (**B**) Relationship between structural similarity and absolute prediction error. (**C**) MAE across Tanimoto similarity intervals. (**D**) Similarity-based risk-coverage analysis. (**E**) Pearson correlation matrices of molecular descriptors under random (left) and scaffold (right) splits. (**F**) External MAE after leave-one-descriptor-out retraining of RF (upper) and XGBoost (lower) models. Top five descriptors ranked by mean absolute SHAP values for (**G**) RF-Random, (**H**) RF-Scaffold, (**I**) XGBoost-Random and (**J**) XGBoost-Scaffold. Error bars in Fig. 3C represent 95% bootstrap CIs. Molecular descriptor labels A–V in Fig. 3E and 3F are defined in Supplementary Table S4.

Consistent with the descriptor removal analysis, SHAP analysis identified logP as the most influential descriptor across all four models. The mean absolute SHAP values of logP were 1.35 and 1.04 for RF under random and scaffold-based splitting, respectively, and 1.08 and 0.78 for XGBoost under the corresponding splitting strategies (Fig. 3G–J). BertzCT ranked second in both RF models, with mean absolute SHAP values of 0.30 and 0.19, whereas MolMR ranked second in both XGBoost models, with corresponding values of 0.34 and 0.30. FractionCSP3 and MinPartialCharge were also among the five highest-ranked descriptors across all four models.

### Thermodynamic modeling of aqueous solubility

Thermodynamic aqueous solubility was calculated by combining solid-state fusion properties and solution nonideality (Fig. 4A). Enthalpy of fusion (ΔH_fus_) and melting temperature (T_m_) were estimated using XGBoost models trained on external thermophysical property data. The same estimates were subsequently used in the Thermo QSPR models. Direct COSMO-SAC infinite-dilution activity coefficients (γ∞) were used for the solid-liquid equilibrium calculations at 298.15 K. For 178 compounds with both experimental fusion properties available, the estimated enthalpies of fusion yielded an R^2^ of 0.738 and an MAE of 3.747 kJ mol^−1^, while melting temperature estimates yielded an R^2^ of 0.646 and an MAE of 41.108 K (Fig. 4B).

**Fig. 4.**
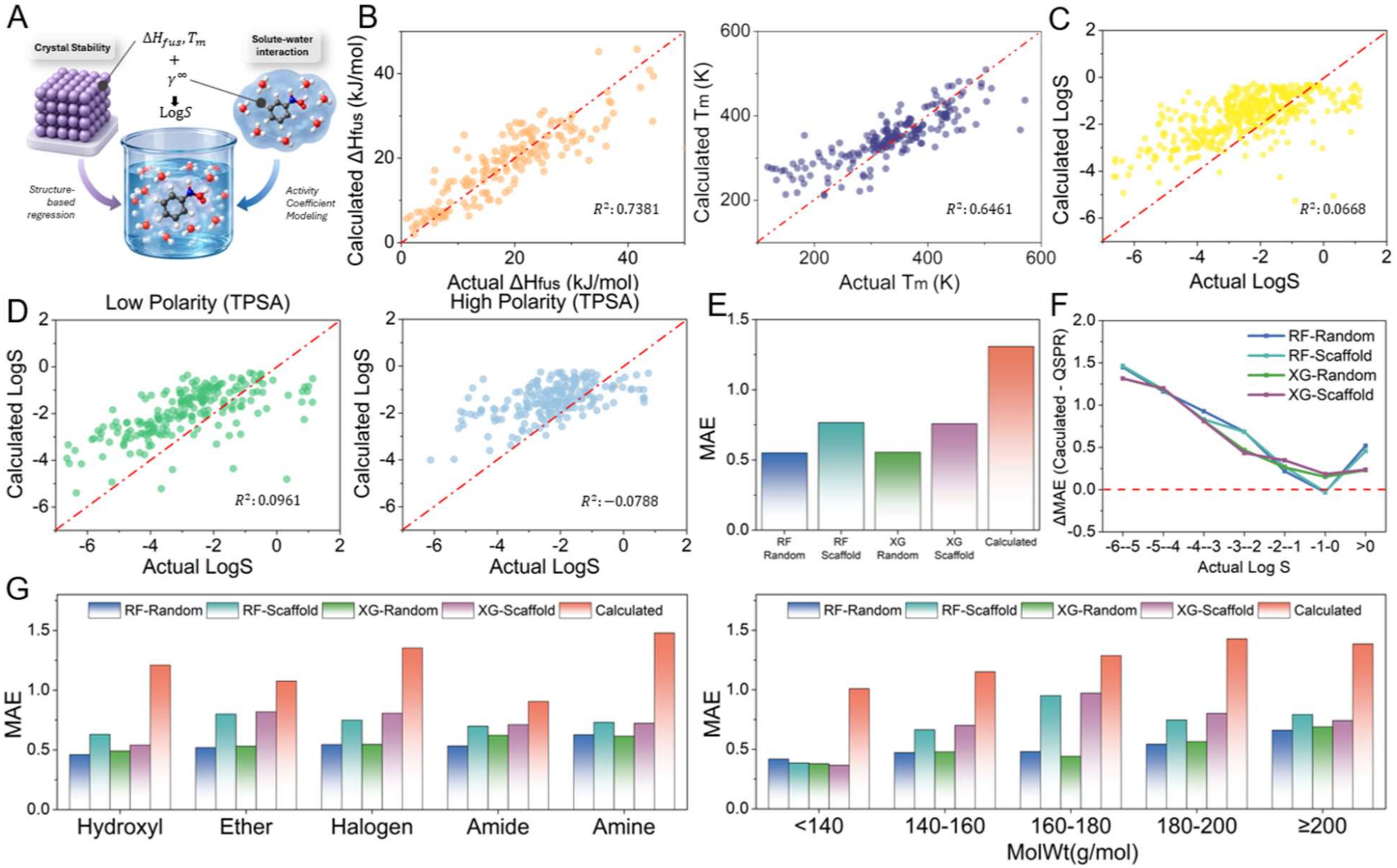
Structure-based thermodynamic prediction of aqueous solubility and evaluation of prediction performance across molecular characteristics. (**A**) Schematic of the thermodynamic solubility prediction framework integrating fusion properties and COSMO-SAC activity coefficients. (**B**) Experimental versus calculated fusion enthalpy (left) and melting temperature (right) (n = 178). (**C**) Experimental versus directly calculated logS for 398 compounds in the random test set that met the solid-liquid equilibrium criteria. (**D**) The same 398 compounds grouped by TPSA (≤37.34 Å^2^, n = 199, and >37.34 Å^2^, n = 199). (**E**) MAE of RF, XGBoost, and direct thermodynamic calculations on matched compounds within the random (n = 398) and scaffold (n = 266) test sets. (**F**) Difference in MAE between the thermodynamic calculation and each QSPR model across experimental logS intervals, calculated as MAE(thermodynamic calculation) − MAE(QSPR). (**G**) MAE stratified by functional group (left: hydroxyl, ether, halogen, amide, and amine) and molecular weight (right: <140, 140–<160, 160–<180, 180–<200, and ≥200 g mol^−1^).

Among the 398 compounds in the random test set that met the solid-liquid equilibrium criteria, the direct calculations yielded an R^2^ of 0.067 and an MAE of 1.207 log units (Fig. 4C). At the median TPSA of 37.34 Å^2^, the subset was divided into a lower-TPSA group (≤37.34 Å^2^, n = 199) and a higher-TPSA group (>37.34 Å^2^, n = 199). The MAEs were 1.337 and 1.078 log units, respectively, and the corresponding R^2^ values were 0.096 and −0.079 (Fig. 4D). The differing error and R^2^ patterns reflect the distinct distributions of measured solubility across these groups. Direct thermodynamic calculations yielded higher MAEs than RF and XGBoost on the matched random (n = 398) and scaffold (n = 266) test subsets (Fig. 4e). Comparisons across experimental logS intervals revealed larger differences in prediction error between the thermodynamic and machine learning approaches at low logS values (Fig. 4F).

In the functional group analysis, the thermodynamic approach exhibited relatively low MAEs for amide- and ether-containing compounds, whereas higher errors were observed for halogen- and amine-containing compounds (Fig. 4G). In the analysis by molecular weight, the lowest MAE was observed for compounds with MW below 140 g mol^−1^, and prediction errors generally increased with MW. The performance of thermodynamic solubility calculations varied with molecular polarity, functional group composition, and molecular weight.

### Thermodynamic contributions to QSPR prediction bias and integrated model performance

To investigate whether the relative solid-state and solution-phase contributions were associated with systematic QSPR errors, 315 neutral, single-component compounds with positive estimated fusion enthalpies, predicted Tm above 298.15 K, and directly calculated activity coefficients were stratified into four thermodynamic regimes according to the relative magnitudes of the fusion and solution-phase contributions, using thresholds of 0.755 and 1.96, respectively (Fig. 5A). The conventional XGBoost model exhibited the largest positive mean error in the high-fusion/low-solution-penalty regime (+0.573 log units, n = 120), whereas the low-fusion/high-solution-penalty regime exhibited a negative mean error (−0.215, n = 62). Smaller mean errors were observed when both terms were high (+0.135, n = 95) or low (+0.028, n = 38). This pattern indicates a directional association between the relative thermodynamic contributions and QSPR bias. The thermodynamics-integrated QSPR model (Thermo QSPR) reduced the positive mean error from +0.573 to +0.549 in the high-fusion/low-solution-penalty regime and shifted the negative mean error from −0.215 to −0.170 in the converse regime (Fig. 5B). Mean error also decreased from +0.135 to +0.088 when both contributions were high, whereas it increased from +0.028 to +0.107 when both were low. Thus, integration generally shifted predictions toward the experimental reference in the contrasting regimes, but the correction was incomplete and was not uniform across all domains. The overall MAE within these 315 compounds decreased from 0.748 to 0.714 log units.

**Fig. 5.**
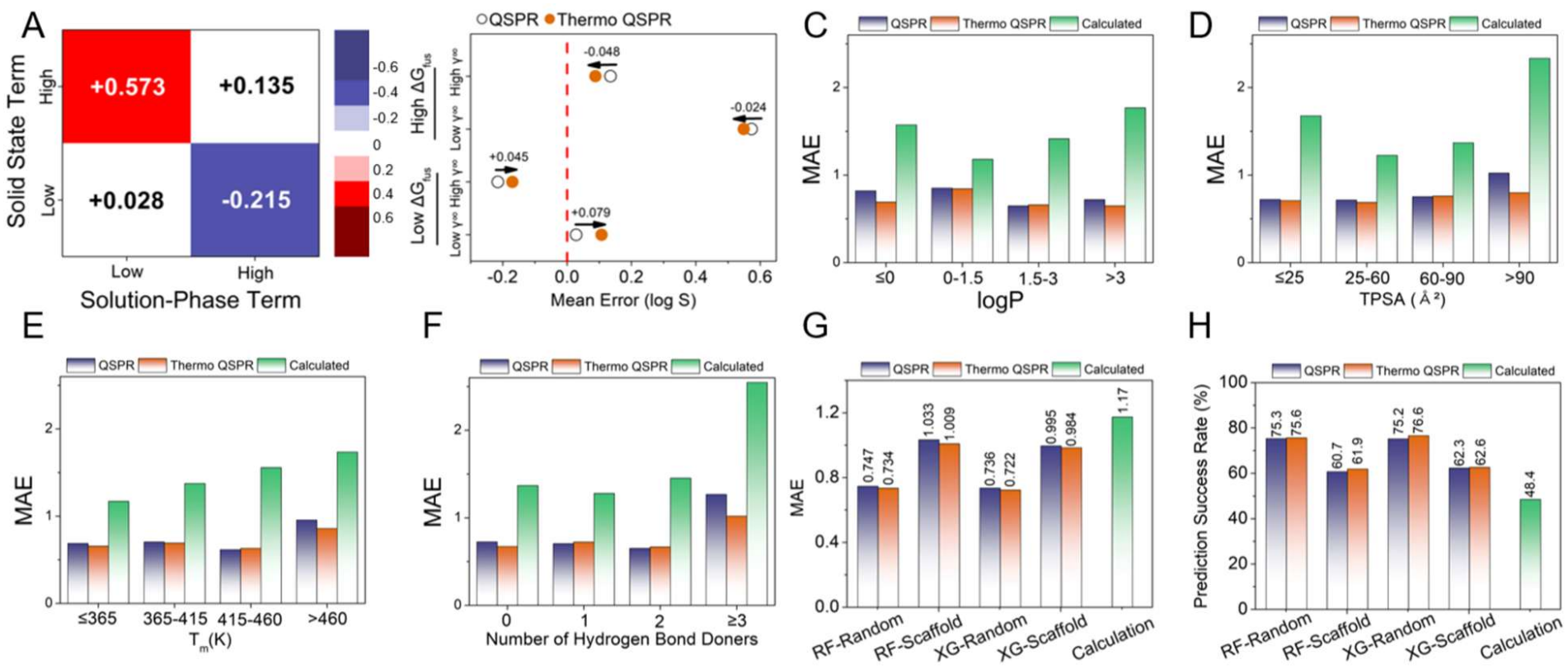
Integration of thermodynamic properties into QSPR models for aqueous solubility prediction. (**A**) Distribution of the mean prediction error of the conventional QSPR model across four regions defined by the solid-state and solution-phase thermodynamic contributions. (**B**) Changes in the mean prediction error following the incorporation of estimated enthalpy of fusion (Δ*H*_fus_), melting temperature (Tₘ), and logarithm of the infinite-dilution activity coefficient (log_10_γ^∞^) into the QSPR model. Arrows indicate the direction of prediction bias correction, and the dashed red line represents zero mean error. Comparison of the mean absolute error (MAE) of conventional QSPR, thermodynamics-integrated QSPR (Thermo QSPR), and direct thermodynamic calculations across different ranges of (**C**) logP, (**D**) topological polar surface area (TPSA), (**E**) melting temperature (Tₘ), and (**F**) number of hydrogen bond donors. Comparison of (**G**) MAE and (**H**) prediction success rates for random forest (RF) and extreme gradient boosting (XGBoost) models under random and scaffold splitting, with and without thermodynamic descriptors, alongside direct thermodynamic calculations.

The magnitude of improvement varied with molecular properties (Fig. 5C–F). For logP ≤0, the MAE decreased from 0.820 to 0.691 (15.8%; n = 53), and 83.0% of these compounds belonged to the high-fusion/low-solution-penalty regime. A similar association was observed for TPSA >90 Å^2^ (1.022 to 0.798; 21.9%; n = 26; 92.3% in this regime), estimated melting temperatures >460 K (0.956 to 0.858; 10.3%; n = 80; 90.0%), and at least three hydrogen bond donors (1.267 to 1.019; 19.5%; n = 25; 96.0%). Conversely, prediction errors increased slightly for compounds with one or two hydrogen bond donors. Direct thermodynamic estimates were less accurate across these bins, suggesting that supplying thermodynamic properties to the empirical model was more effective than using the approximate equilibrium expression alone.

Across the complete test sets (n = 1,976 per split), thermodynamic descriptor integration reduced RF MAEs from 0.747 to 0.734 under random splitting and from 1.033 to 1.009 under scaffold splitting. The corresponding XGBoost MAEs decreased from 0.736 to 0.722 and from 0.995 to 0.984, respectively (Fig. 5G). The proportions of predictions within one log unit increased from 75.3% to 75.6% and from 60.7% to 61.9% for RF, and from 75.2% to 76.6% and from 62.3% to 62.6% for XGBoost (Fig. 5H). Reductions in MAE were observed for compounds with both directly calculated and structure-based estimates of activity coefficients (Supplementary Table S2). Ablation analysis showed that the contributions of individual thermodynamic descriptors varied across model architectures and splitting strategies (Supplementary Table S3). Overall improvements were modest across the complete test sets but more pronounced in selected physicochemical subgroups.

## Discussion

This study combines structural generalizability assessment with a thermodynamic analysis of solubility prediction errors. Conventional QSPR achieved higher accuracy than direct thermodynamic calculation overall, yet systematic signed errors emerged when the solid-state and solution-phase contributions contrasted. By incorporating independently estimated fusion properties and calculated activity coefficients into the QSPR model, these errors were partially mitigated. The main contribution is therefore the identification of physicochemically defined regimes of prediction bias and the evaluation of thermodynamic feature integration within those regimes, rather than a large improvement in global model accuracy.

Dataset splitting had a substantial effect on the assessment of QSPR model generalizability. Under random splitting, the distributions of major physicochemical properties were similar between the training and test sets. In contrast, scaffold splitting produced greater differences in the distributions of MW, polar surface area, and aqueous solubility, accompanied by reduced internal predictive performance. However, models trained under the two splitting strategies showed comparable accuracy during independent external validation. Llompart et al. (2024) reported that high internal validation performance of existing solubility prediction models may not adequately reflect their accuracy for new compounds and emphasized the importance of data quality and chemical applicability. A similar trend was observed in the present study, in which structural differences induced by dataset splitting coincided with changes in physicochemical distributions. These results suggest that both structural independence and the property distributions of the training and evaluation sets should be considered when assessing model generalizability.

Low similarity to training compounds was associated with larger prediction errors, but high structural similarity did not ensure reliable prediction. This finding is consistent with the need to evaluate generalizability alongside conventional performance metrics (Lovrić et al. 2021). Descriptor removal and SHAP analyses identified logP as a major predictor across RF and XGBoost. Lipophilicity provides information on molecular partitioning but does not directly account for the free energy of fusion. Compounds with favorable solution-phase contributions may therefore exhibit low aqueous solubility when the fusion penalty is high, whereas a low fusion penalty may partially compensate for unfavorable solution-phase contributions. The opposite prediction biases observed in these two regimes suggest that conventional QSPR models do not fully capture the balance between the thermodynamic contributions governing aqueous solubility. Thermodynamic cycles have previously been used to estimate intrinsic aqueous solubility (Palmer et al. 2008), and COSMO-SAC has been applied to pharmaceutical solid-liquid equilibria (Mahmoudabadi and Pazuki 2020). Direct calculation in the present study was limited by uncertainty in fusion estimates, the approximation of infinite-dilution activity coefficients, and neglected heat-capacity contributions. Individual thermodynamic quantities provide complementary information on the physicochemical factors governing aqueous solubility, even when direct equilibrium calculations yield inaccurate predictions. Their integration into QSPR models enables nonlinear relationships between thermodynamic properties, molecular structure, and aqueous solubility to be captured without relying on a fixed equilibrium expression. As demonstrated in Fig. 5, this approach reduces opposing prediction biases in regions where the fusion and solution-phase contributions differ substantially, demonstrating the value of incorporating thermodynamic information into structure-based solubility prediction.

The larger relative MAE reductions in compounds with low logP, high TPSA, high estimated melting temperature, and multiple hydrogen bond donors are notable for pharmaceutical screening. These properties were associated with a high prevalence of the high-fusion/low-solution-penalty regime in the evaluated subset. Polar functional groups can favor hydration while also participating in intermolecular interactions within crystals. The improvements suggest that explicit fusion-property information may be particularly useful for such compounds.

Several limitations should be considered. Fusion properties were estimated from molecular structure and cannot distinguish polymorphs, hydrates, or solvates sharing the same molecular representation. The thermodynamic calculations do not explicitly account for ionization, pH-dependent apparent solubility, or differences in experimental protocols. Moreover, direct activity coefficients were available for only 3,415 of the 9,878 compounds, while the remaining 6,463 values were estimated by a structure-based surrogate trained on the calculated coefficient. The modest overall improvement, retrospective subgroup definition, and lack of independent external validation of Thermo QSPR limit the generality of the present findings. Experimental characterization of solid forms and solubility under defined conditions is needed before candidate-specific formulation decisions. Experimental solubility records may also reflect heterogeneous measurement conditions and endpoint definitions (Sorkun et al. 2019).

In conclusion, conventional QSPR provided efficient solubility prediction but exhibited errors associated with structural novelty and the relative solid-state and solution-phase thermodynamic contributions. Integrating estimated fusion properties and activity coefficients yielded modest aggregate improvements and larger improvements in selected physicochemical subgroups. The combined structural and thermodynamic assessment provides a basis for identifying unreliable solubility predictions and prioritizing experimental characterization during drug candidate screening.

## Methods

### Dataset preparation and preprocessing

AqSolDB and four external datasets were used for QSPR model development and validation (Table 2). The curated AqSolDB dataset containing 9,878 compounds was used for internal model development. External validation was performed using 1,649 compounds from OChemUnseen (n = 1,559), Lovrić (n = 56), and the tight (n = 20) and loose (n = 14) sets of the Second Solubility Challenge. The SMILES representation of each compound was standardized using RDKit (RDKit n.d.), and duplicate compounds were identified using molecular structures and InChIKey identifiers. Structural duplicates between the external datasets and AqSolDB were removed. Aqueous solubility was expressed as logS, the base-10 logarithm of the molar solubility (mol L^−1^). The prediction target was reported aqueous solubility rather than uniformly defined intrinsic solubility.

**Table 2.** Overview of datasets used for QSPR model development and validation.

| Dataset | Compounds (n) | Purposes | Source |
|---|---|---|---|
| AqsolDB | 9,878 | Model training and internal validation using random and scaffold splits | Sorkun et al. (2019) (curated from nine published solubility datasets) |
| OChemUnseen | 1,559 | External validation on structurally unseen compounds | Llompart et al. (2024) (derived from OCHEM; Sushko et al., 2011) |
| Lovrić | 56 | External validation on drug-like compounds | Lovrić et al. (2021) (compiled from multiple literature sources) |
| Second Solubility Challenge (tight) | 20 | External validation using high-consistency experimental data | Llinàs and Avdeef (2019) |
| Second Solubility Challenge (Loose) | 14 | External validation using higher-variability experimental data | Llinàs and Avdeef (2019) |

### Molecular descriptor calculation and dataset splitting

Twenty-two 2D molecular descriptors were calculated from the SMILES representation of each compound using RDKit: MolWt, LogP, TPSA, NumHDonors, NumHAcceptors, NumRotatableBonds, FractionCSP3, RingCount, NumAromaticRings, MolMR, BertzCT, HeavyAtomCount, NumHeteroatoms, MaxPartialCharge, MinPartialCharge, LabuteASA, fr_halogen, fr_Ar_OH, fr_Al_OH, fr_COO, fr_NH2, and fr_ether.

For internal model development, random splitting and Bemis-Murcko scaffold-based splitting (Bemis and Murcko 1996) was applied independently to AqSolDB, yielding a training set of 7,902 compounds (80%) and a test set of 1,976 compounds (20%) for each strategy. The distributions of molecular weight (MW), logP, topological polar surface area (TPSA), and experimental logS were compared to assess differences in physicochemical properties between the resulting datasets. The complete list of molecular descriptors is provided in Supplementary Table S4.

### QSPR model development and external validation

Four models were developed for aqueous solubility prediction: linear regression using logP alone, ridge regression using all 22 descriptors (Hoerl and Kennard 1970), RF (Breiman 2001), and XGBoost (Chen and Guestrin 2016). The RF model comprised 100 trees with a maximum depth of 20. For XGBoost, the number of trees, maximum depth, learning rate, subsample ratio, and column sampling ratio were set to 300, 6, 0.05, 0.8, and 0.8, respectively. The random seed was set to 42.

Each model was trained independently on the training sets generated by random and scaffold splitting and evaluated on the corresponding internal test sets. The trained models were subsequently applied to independent external datasets to assess predictive performance and generalizability to new compounds. The hyperparameter settings of the RF and XGBoost models are summarized in Supplementary Table S5.

### Structural similarity, prediction errors, and descriptor analysis

Structural similarity between external and training compounds was calculated using the Tanimoto coefficient (Bajusz et al. 2015) based on 2,048-bit Morgan fingerprints with a radius of 2 (Rogers and Hahn 2010). The maximum similarity to any training compound was determined for each external compound. Compounds with absolute prediction errors exceeding 2 logS units in all four RF and XGBoost models trained under random and scaffold splits were classified as the common high-error group. The similarity distributions of the high-error and remaining compounds were compared using empirical cumulative distribution functions and the Kolmogorov-Smirnov test.

The mean absolute error (MAE) was calculated for intervals of nearest-training-compound similarity. A risk-coverage analysis was conducted over coverage levels of 10–100% by progressively including compounds in descending order of similarity. Correlations among the 22 molecular descriptors were assessed using Pearson correlation coefficients. Changes in external MAE were determined by leave-one-descriptor-out analysis, in which models were retrained using the same settings after removing each descriptor individually. TreeSHAP values were calculated for 500 compounds selected from the internal test sets of each of the four RF and XGBoost models to assess the contributions of individual descriptors to the predictions (Lundberg and Lee 2017, Lundberg et al. 2020).

### Estimation of fusion properties from molecular structure

Solid-state fusion properties were estimated from molecular structures independently of the QSPR solubility models. Melting temperature (*T*_m_) and enthalpy of fusion (Δ*H*_fus_) were estimated independently of AqSolDB solubility labels using XGBoost regression models.

The property models used 21 RDKit descriptors and 128-bit Morgan fingerprints (radius 2), with 19,790 and 2,885 training molecules for Tm and ΔHfus, respectively (Supplementary Table S6). The models were developed using the external Tmp_DB and dHfus_DB data, excluding structures matching the original 3,415 target compounds by connectivity. Experimental thermal property data for known external compounds were used to estimate fusion properties, which were subsequently incorporated into the thermodynamic calculations.

### Calculation of activity coefficients using COSMO-SAC

Infinite-dilution activity coefficients in water at 298.15 K were obtained using the Hsieh et al. (2010) three-profile COSMO-SAC formulation. Molecular σ-profiles were retrieved from the PubChemQC COSMO σ-profile database (Kim and Kwon 2026) by exact full InChIKey matching. The archived calculations used the sequentially refitted interaction parameters, 153 profile bins, and a damped fixed-point solver (relative tolerance 10⁻⁸, maximum 800 iterations, damping 0.5). The activity coefficient was calculated as the sum of residual and combinatorial contributions in natural logarithmic form, then converted to log₁₀γ∞. Direct values were available for 3,415 compounds. The calculation settings used for COSMO-SAC are summarized in Supplementary Table S7.

### Aqueous solubility calculation based on solid-liquid equilibrium

Assuming chemical potential equilibrium between the solid solute and its saturated aqueous solution, the solute mole fraction at saturation (*x*_sat_) and the corresponding activity coefficient (γ_sat_) satisfy the following relationship:

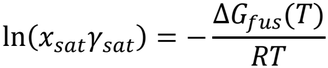

where Δ*G*_fus_(*T*) is the Gibbs free energy difference for the transition of the pure solid to a hypothetical pure liquid at the calculation temperature, R is the gas constant, and T is the absolute temperature.

Neglecting the heat capacity difference associated with fusion and approximating Δ*H*_fus_(*T*) by the enthalpy of fusion at the melting temperature yields the following expression:

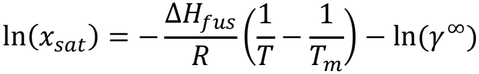

The activity coefficient in the saturated solution was approximated by its infinite-dilution value (γ_sat_ ≈ γ^∞^). Under the dilute-solution approximation, the molar concentration of water at 298.15 K was taken as 55.34 mol L^−1^ to convert the saturation mole fraction to molar solubility. Aqueous solubility was calculated using the following expression.

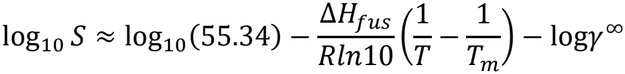

The temperature was set to 298.15 K. The calculation temperature was set to 298.15 K. To ensure the physical applicability of the solid-liquid equilibrium approximation, the analysis was restricted to neutral, single-component compounds with positive estimated enthalpies of fusion, estimated melting temperatures above 298.15 K, directly calculated activity coefficients, and calculated saturation mole fractions of 0.01 or less. In total, 398 and 266 compounds met these criteria in the random and scaffold test sets, respectively.

### Comparison of QSPR predictions and thermodynamic calculations

Within each test set, we compared direct thermodynamic estimates with predictions from the corresponding RF and XGBoost models for the same compounds, using the same experimental logS values as references. Compound-level differences in absolute error and error patterns across models were examined to assess whether the two approaches exhibited similar prediction failures for individual compounds. Predictive performance was further compared across experimental logS intervals and according to molecular polarity, functional groups, and molecular weight.

### Thermodynamic descriptor integration and regime-stratified evaluation

For Fig. 5, the original AqSolDB partitions were retained (7,902 training and 1,976 test compounds per split). The integration analysis used the same XGBoost estimates of melting temperature and enthalpy of fusion as Fig. 4. Inputs comprised 21 molecular descriptors and 128-bit Morgan fingerprints with a radius of 2. The external models excluded the 3,415 original thermodynamic target structures by connectivity and did not use AqSolDB solubility labels.

Conventional QSPR used 22 structural descriptors, and Thermo QSPR additionally added estimated enthalpy of fusion and melting temperature, log₁₀γ∞ (25 input columns). Direct COSMO-SAC activity coefficients were available for 3,415 compounds (34.6%). For each split, an XGBoost surrogate was trained on compounds with direct COSMO-SAC coefficients in the training set and used to estimate log₁₀γ∞ for compounds without a direct value. All models were retrained on identical partitions using the settings described above (seed 42).

To characterize QSPR prediction errors in relation to the thermodynamic contributions to dissolution, two dimensionless terms were defined to represent the solid-state and solution-phase contributions. The fusion term (F) was expressed as ΔGfus/(RT ln 10) = ΔHfus(1/T − 1/Tm)/(R ln 10), and the solution-phase term (A) was defined as log₁₀γ∞.

The regime analysis was conducted on 315 neutral, single-component compounds from the scaffold test set with positive estimated enthalpies of fusion, estimated melting temperatures above 298.15 K, and directly calculated activity coefficients. Unlike the solid-liquid equilibrium evaluation, this analysis was not restricted by the saturation mole fraction criterion. The median values of F (0.755) and A (1.96) were determined from 2,168 compounds in the scaffold training set that satisfied the same eligibility criteria and were used as thresholds to classify the test compounds into four thermodynamic regimes. Values at or above the respective medians were classified as high. Prediction bias within each regime was quantified as the mean signed difference between predicted and experimental log S values. Bias shifts were determined by subtracting the mean signed error of conventional QSPR from that of Thermo QSPR.

To examine the dependence of predictive performance on molecular properties, the same compounds were stratified by logP, TPSA, estimated melting temperature, and hydrogen bond donor count (Fig. 5C–F). The MAE and relative prevalence of the contrasting thermodynamic regimes were evaluated within each subgroup. Prediction success was defined as an absolute prediction error of one log unit or less.

### Statistical analysis

Predictive performance was assessed using MAE, root mean squared error (RMSE), and the coefficient of determination (R^2^), calculated as follows:

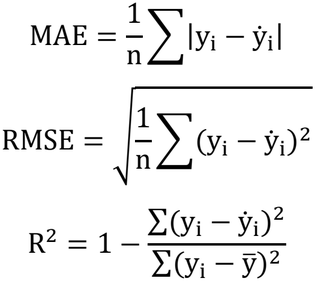

where y_i_ is the experimental logS, ẏ_i_ is the predicted logS, and ȳ is the mean experimental logS in the test set. Differences in the mean molecular properties between the training and test sets generated by each splitting strategy were quantified using the standardized mean difference (SMD):

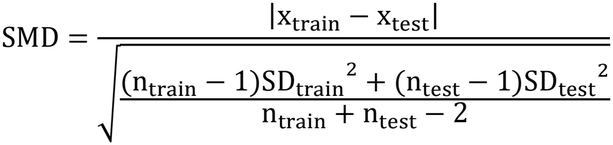

Improvement over the logP-only model was quantified as the difference in MAE between the two models. Confidence intervals (CIs) were obtained using the 2.5th and 97.5th percentiles of nonparametric bootstrap distributions with compounds as the sampling units. Paired bootstrap resampling was performed 10,000 times for internal model comparisons and 5,000 resamples were used for external structural subgroup analyses. Where symmetric error bars were required in the figures, half the total CI width was used.

## Notes

### Competing Interest Statement

The authors have declared no competing interest.

