## Supplementary Table S1 for "Integration of thermodynamic descriptors into quantitative structure-property relationship models for aqueous solubility prediction in drug discovery"

*Corresponding authors: bsy7863@skku.edu, jeyunjo@skku.edu

### Table of Contents



| Table of Contents | Page |
| --- | --- |
| **Table S1:** Mean absolute errors of QSPR models across external validation datasets | S3 |
| **Table S2:** Predictive performance of conventional and thermodynamics-integrated QSPR models according to the source of activity coefficients | S4 |
| **Table S3:** Ablation analysis of thermodynamic descriptors in aqueous solubility prediction | S5 |
| **Table S4.** List of molecular descriptors used in this study | S6 |
| **Table S5**: Hyperparameter settings of the Random Forest and XGBoost models | S7 |
| **Table S6:** Structural variables used for the estimation of melting temperature and enthalpy of fusion | S8 |
| **Table S7:** Computational settings for COSMO-SAC calculations | S9 |

**Table S1.** Mean absolute errors of QSPR models across external validation datasets

| Dataset | N | RF Random | RF Scaffold | XGBoost Random | XGBoost Scaffold |
| --- | --- | --- | --- | --- | --- |
| All external | 1,649 | 1.0746 | 1.0670 | 1.0660 | 1.0746 |
| OChemUnseen | 1,559 | 1.0790 | 1.0701 | 1.0692 | 1.0754 |
| Lovrić | 56 | 0.9439 | 0.9362 | 0.9422 | 0.9698 |
| SC2019 tight | 20 | 0.9721 | 1.0514 | 1.0015 | 1.0876 |
| SC2019 loose | 14 | 1.2483 | 1.2779 | 1.2964 | 1.3883 |

**Table S2.** Predictive performance of conventional and thermodynamics-integrated QSPR models according to the source of activity coefficients.

| Activity coefficient source | Model | Split | N | QSPR MAE | Thermo QSPR MAE | MAE reduction (%) |
|---|---|---|---|---|---|---|
| Direct COSMO-SAC | RF | Random | 717 | 0.543 | 0.539 | 0.8 |
| | RF | Scaffold | 337 | 0.741 | 0.715 | 3.5 |
| | XG | Random | 717 | 0.537 | 0.533 | 0.7 |
| | XG | Scaffold | 337 | 0.735 | 0.704 | 4.2 |
| Structure-based estimation | RF | Random | 1,259 | 0.862 | 0.846 | 1.9 |
| | RF | Scaffold | 1,639 | 1.093 | 1.069 | 2.2 |
| | XG | Random | 1,259 | 0.849 | 0.830 | 2.2 |
| | XG | Scaffold | 1,639 | 1.049 | 1.041 | 0.7 |

**Table S3.** Ablation analysis of thermodynamic descriptors in aqueous solubility prediction

| $\Delta H_{fus}$ | $T_m$ | $\log\gamma^{\infty}$ | $\Delta G_{fus}$ | Number of Descriptors | RF Random | RF Scaffold | XG Random | XG Scaffold |
|---|---|---|---|---|---|---|---|---|
| x | x | x | x | 22 | 0.7466 | 1.0332 | 0.7357 | 0.9954 |
| o | x | x | x | 23 | 0.7490 | 1.0256 | 0.7363 | 0.9881 |
| x | o | x | x | 23 | 0.7437 | 1.0252 | 0.7242 | 0.9726 |
| x | x | o | x | 23 | 0.7431 | 1.0258 | 0.7317 | 0.9925 |
| o | o | x | x | 24 | 0.7413 | 1.0131 | 0.7241 | 0.9708 |
| o | x | o | x | 24 | 0.7395 | 1.0190 | 0.7270 | 0.9906 |
| x | o | o | x | 24 | 0.7397 | 1.0185 | 0.7170 | 0.9760 |
| o | o | o | x | 25 | 0.7343 | 1.0086 | 0.7224 | 0.9837 |
| x | x | x | o | 23 | 0.7477 | 1.0183 | 0.7338 | 0.9915 |
| x | x | o | o | 24 | 0.7424 | 1.0175 | 0.7286 | 0.9903 |

All values represent MAE in log units (n = 1,976 per split). Each model includes the 22 structural descriptors. The symbols o and x indicate the inclusion and exclusion of thermodynamic descriptors, respectively.

**Table S4.** List of molecular descriptors used in this study

| Label | Descriptor | Explanation | Label | Descriptor | Explanation |
| --- | --- | --- | --- | --- | --- |
| A | MolWt | Molecular weight | L | HeavyAtomCount | Number of heavy atoms |
| B | LogP | Calculated lipophilicity | M | NumHeteroatoms | Number of heteroatoms |
| C | TPSA | Topological polar surface area | N | MaxPartialCharge | Maximum partial charge |
| D | NumHDonors | Hydrogen bond donor count | O | MinPartialCharge | Minimum partial charge |
| E | NumHAcceptors | Hydrogen-bond acceptor count | P | LabuteASA | Labute approximate surface area |
| F | NumRotatableBonds | Rotatable bond count | Q | fr_halogen | Halogen fragment count |
| G | FractionCSP3 | Fraction of sp3 carbon atoms | R | fr_Ar_OH | Aromatic hydroxyl fragment count |
| H | RingCount | Total ring count | S | fr_Al_OH | Aliphatic hydroxyl fragment count |
| I | NumAromaticRings | Aromatic ring count | T | fr_COO | Carboxylic acid fragment count |
| J | MolMR | Molecular refractivity | U | fr_NH2 | Primary amine fragment count |
| K | BertzCT | Bertz molecular complexity | V | fr_ether | Ether fragment count |

**Table S5.** Hyperparameter settings of the Random Forest and XGBoost models

| Hyperparameter | Random Forest | XGBoost |
| --- | --- | --- |
| n_estimators | 100 | 300 |
| learning_rate | | 0.05 |
| max_depth | 20 | 6 |
| subsample | | 0.8 |
| colsample_bytree | | 0.8 |

**Table S6.** Structural variables used for the estimation of melting temperature and enthalpy of fusion

| Category | Features | N |
| --- | --- | --- |
| Size and polarity | MolWt, LogP, TPSA, LabuteASA, MolMR | 5 |
| Hydrogen bonding and flexibility | HBD, HBA, RotBonds, FractionCSP3 | 4 |
| Rings and topology | Rings, AromaticRings, AliphaticRings, AromaticHeterocycles, SaturatedRings, SpiroAtoms, BridgeheadAtoms | 7 |
| Composition and charge | HeavyAtoms, Heteroatoms, AmideBonds, FormalCharge, NumRadicalElectrons | 5 |
| Molecular fingerprint | Binary Morgan fingerprint, radius 2 | 128 |
| Total | 21 descriptors + 128 fingerprint bits | 149 |

**Table S7.** Computational settings for COSMO-SAC calculations

| Parameter | Specification |
| --- | --- |
| Thermodynamic model | Hsieh-2010 COSMO3 |
| Sigma-profile types | NHB, OH, OT |
| Quantum chemical method | BP86/def2-SVP |
| Quantum chemistry package | PySCF |
| Cavity model | Klamt cavity |
| van de Waals scaling factor | 1.0 |
| Solvent | Water |
| Temperature | 298.15 K |
| Sigma-profile bins | 153 |
| Effective segment area | 7.25 $Å^2$ |
| Coordination number | 10 |
| Solver tolerance | $10^{-8}$ |
| Maximum iterations | 800 |
| Damping factor | 0.5 |
| Concentration condition | Infinite dilution |
